# Can three-dimensional root architecture be reconstructed from minirhizotron observations?

**DOI:** 10.64898/2026.11.28.769870

**Authors:** Takashi S. T. Tanaka, Marco Lombardi, Eusun Han

## Abstract

Minirhizotrons provide repeated root observations under field conditions but capture only a limited portion of the three-dimensional (3D) root system architecture (RSA). Using synthetic minirhizotron observations, we evaluated whether 3D RSA could be reconstructed from synthetic minirhizotron observations through inverse modelling or machine-learning-based (ML-based) inference. Eight model parameters were evaluated under two scenarios differing in prior knowledge of root elongation, three replicate levels and four planting configurations. ML-based inference generally recovered parameters more accurately than inverse modelling. When elongation parameters were known, first-order branching probability (R² = 0.63) and axial-root gravitropism (R² = 0.55) were best recovered, whereas branching angle remained poorly identified. Increasing replication improved ML-based inference, particularly between one and seven replicates. However, inverse modelling better reconstructed root length density when elongation parameters were unknown. Substantial equifinality occurred in inverse modelling, whereby close agreement with minirhizotron observations did not guarantee accurate structural reconstruction. Wide-row configurations also showed poorer structural recovery than narrow-row configurations. These findings demonstrate that minirhizotron observations can recover some root architectural parameters but cannot uniquely determine the complete 3D RSA. Replicated observations, complementary measurements, and improved sampling geometry are therefore important for reliable RSA model calibration.

**Highlight:** Simulation-based inference reveals which root architectural traits can be recovered from minirhizotron observations and how replication and sampling geometry constrain three-dimensional root system reconstruction.

## 1. Introduction

Root system architecture (RSA), defined by the spatial configuration of roots in soil, plays a central role in plant acquisition of water and nutrients and consequently influences crop productivity and responses to environmental stress (Lynch, 2022). Architectural traits such as rooting depth, root growth angle, elongation, and lateral branching determine how effectively plants explore spatially and temporally heterogeneous soil resources and have therefore received increasing attention in crop physiology, phenotyping, and breeding (Atkinson *et al*., 2019; Lynch, 2022). Characterizing RSA under field conditions is particularly important for understanding root–soil and root–root interactions, including belowground competition and complementarity in diversified cropping systems, as well as the spatial distribution of root-derived carbon inputs within the soil profile. However, compared with aboveground plant traits, RSA remains difficult to characterize because roots develop within an opaque and heterogeneous soil environment (Gregory *et al*., 2022). Consequently, the complete three-dimensional (3D) architecture of field-grown root systems is rarely accessible through direct observations.

A range of approaches has been developed to characterize roots in soil, but each captures only part of the spatial or temporal complexity of the root system. Destructive approaches such as trench profiling (Han *et al*., 2015), and soil coring (Wasson *et al*., 2014) provide information on root distribution but generally provide only snapshots of root systems and prevent repeated observation of the same roots. 3D imaging techniques such as X-ray computed tomography (CT) and magnetic resonance imaging (MRI) can visualize root systems non-destructively in soil (Atkinson *et al*., 2019; Teramoto *et al*., 2020), but their application is generally constrained by sample dimensions, throughput, imaging conditions, and computational requirements (Hou *et al*., 2022; Teramoto and Uga, 2024). Therefore, there is a need for rapid and practical approaches to estimate plausible 3D RSA from more readily obtainable root observations. Minirhizotrons provide a complementary approach in which transparent tubes installed in the soil allow repeated, non-destructive observation of roots under field conditions (Johnson *et al*., 2001; Lombardi *et al*., 2025). Recent advances in computer vision and deep learning have substantially reduced the effort required to extract quantitative root traits from such images (Bauer *et al*., 2022; Smith *et al*., 2022), opening opportunities to integrate these observations with 3D RSA modelling. Recent model-based studies have investigated the relationship between planar root length density obtained from simulated minirhizotron images and volumetric root length density, highlighting the influence of underlying RSA and sampling design (Landl *et al*., 2026). These studies provide a basis for developing model-based approaches to estimate 3D RSA from repeated two-dimensional (2D) root observations.

Mechanistic RSA models, including root-focused functional–structural plant modelling (FSPM) frameworks, offer a potential means of linking such partial observations to the development of the complete 3D root system. These models describe root growth through biologically interpretable parameters controlling processes such as elongation, branching, root growth angle, and tropic responses (Pagès *et al*., 2004; Schnepf *et al*., 2018). If these parameters can be estimated from field observations, simulated RSA may provide information on portions of the root system that are not directly observed. However, parameterization remains challenging because multiple parameter combinations may generate similar observable root characteristics, while stochasticity in root development introduces additional variation. Such stochasticity accounts for natural variability in developmental processes, such as lateral root emergence and growth direction, through their probabilistic representation in the model. Consequently, even identical parameter sets can generate different realizations of RSA.

Several studies have therefore examined whether field-derived root measurements contain sufficient information to constrain RSA models. Garré *et al*. (2012) used time-series minirhizotron observations to parameterize the RootTyp model for spring barley. They demonstrated that some basic architectural parameters could be constrained by minirhizotron-derived root-arrival curves, but that additional processes and parameters could not be uniquely identified from the available observations. The study consequently highlighted the need for greater spatial and temporal observational information. Using a virtual-experiment approach, Morandage *et al*. (2019) subsequently used CRootBox to evaluate the sensitivity of different field root-sampling methods, including minirhizotron observations, to underlying RSA parameters. Ziegler *et al*. (2019) further demonstrated the use of likelihood-free inference for parameter estimation and model selection in mechanistic root architecture models. Morandage *et al*. (2021) used stochastic CRootBox simulations and Bayesian inversion to examine the recovery of known RSA parameters from synthetic soil-core observations, showing that several influential architectural parameters could be recovered under controlled conditions. More recently, Landl *et al*. (2026) used CPlantBox to establish a virtual minirhizotron experiment and investigate how 2D minirhizotron measurements relate to the underlying 3D root distribution. Together, these studies demonstrate the potential of combining sparse root observations with RSA models, while also highlighting persistent challenges related to parameter identifiability, incomplete observation of root architecture, stochastic variability, and computationally demanding model inversion.

Conventional inverse modelling requires repeated forward simulations for each new set of observations. In the context of RSA modelling, this involves repeatedly simulating root growth with different combinations of parameters, such as root elongation rates and branching probabilities, until the simulated root characteristics agree sufficiently well with the observed data. This computational requirement can become substantial for stochastic models in which multiple realizations are needed to separate parameter effects from stochastic variability. Simulation-based inference offers an alternative framework in which synthetic observations generated from a mechanistic simulator are used to learn the relationship between model outputs and their underlying parameters (Cranmer *et al*., 2020). In other words, a machine-learning-based (ML-based) model can be trained on a large number of simulated root systems with known growth parameters to infer which parameters are likely to have generated the observed root characteristics. Once this relationship has been learned, parameter inference for new observations can be performed without repeatedly optimizing the mechanistic model. Such amortized inference approaches are therefore particularly attractive when repeated parameter estimation is required. Although likelihood-free approaches have previously been applied to RSA models (Ziegler *et al*., 2019), the potential of ML-based inference to recover RSA-model parameters directly from spatiotemporal minirhizotron observations, and subsequently reconstruct the corresponding 3D root architecture, remains largely unexplored.

The objective of this study was therefore to quantify how accurately 3D root system architecture can be reconstructed from minirhizotron observations using a mechanistic RSA model. We conducted a fully simulation-based experiment in which both the true model parameters and complete 3D root architectures were known, allowing parameter recovery and structural reconstruction to be evaluated directly. Two parameter-estimation approaches were compared: (i) conventional inverse modelling based on iterative optimization and (ii) ML-based inference trained on synthetic minirhizotron observations. We further examined how reconstruction performance was affected by prior knowledge of root-growth parameters, the number of replicate minirhizotron observations, and planting density and spatial arrangement. This framework allowed us to evaluate not only whether model parameters could be recovered from sparse minirhizotron observations, but also whether the recovered parameters reproduced the underlying 3D root architecture. By doing so, this study aimed to identify opportunities and limitations in inferring root developmental processes and spatial root distributions from minirhizotron observations, thereby informing the design of future root phenotyping experiments.

## 2. Materials and Methods

### 2.1 Overview and Synthetic Evaluation Framework

We evaluated two approaches to parameterizing an RSA model from minirhizotron observations: (i) inverse modelling and (ii) direct ML-based parameter inference. Hereafter, these are referred to as the inverse-modelling approach and the ML-based inference approach, respectively. Although complementary field measurements, such as soil coring, can provide independent estimates of spatial root distributions, neither the true values of all root developmental parameters nor the complete 3D RSA are generally accessible under field conditions. To enable direct evaluation of both parameter recovery and structural reconstruction, we conducted a fully synthetic evaluation using known parameter sets. Synthetic minirhizotron observations were generated by simulating the RSA model with sampled parameters, and both methods were then applied to recover those parameters. This design allowed us to assess parameter recovery accuracy and the degree to which recovered parameters reproduce the underlying 3D root system architecture.

Two calibration scenarios were considered, representing different levels of prior information. In Scenario 1, all eight model parameters were estimated solely from the synthetic minirhizotron observations. This scenario represents a realistic field application in which no complementary destructive measurements are available. In Scenario 2, the four elongation-related parameters were fixed at their ground-truth values, representing a situation in which root elongation dynamics had been independently characterized through additional destructive sampling or prior knowledge. Only the remaining four architectural parameters were estimated.

To assess the influence of stochastic variation in model realizations, each scenario was evaluated using three levels of seed averaging, corresponding to the number of stochastic realizations averaged to represent replicate observations: (k = 1), corresponding to a single stochastic realization and the highest observation variability; (k = 7), corresponding to the mean of seven realizations; and (k = 14), corresponding to the mean of fourteen realizations. This factorial design resulted in six evaluation conditions, comprising two calibration scenarios (Scenario 1 and 2) and three levels of seed averaging (k = 1, 7, and 14). Both parameter-estimation methods were evaluated under each condition. The selection of these values was based on an analysis of stochastic variability and convergence provided in Supplementary Methods S1.

### 2.2 RSA model

The root system was simulated using a segment-based, 3D RSA model implemented in Julia 1.10. The model was designed to represent a generic taproot-based root system typical of dicotyledonous plants, rather than the RSA of a specific crop species. Dataset generation, test case selection, and result aggregation scripts are available at https://github.com/takashi2024/root-fspm-minirhizotron. Individual roots were represented as sequences of rigid segments that grew at discrete daily time steps within a periodic spatial domain. The model included three root orders: order-0 axial roots, order-1 lateral roots emerging from axial roots, and order-2 lateral roots emerging from order-1 roots. Each plant produced a single axial root, and the number of order-1 lateral roots was limited to a maximum of 20 per plant.

#### 2.2.1 Root elongation

Root growth dynamics vary over time and among plant genotypes (Adu *et al*., 2014). To represent temporal variation in root elongation using a parsimonious set of parameters, we assumed that the daily elongation rate gradually increased towards a maximum during plant development. The daily root elongation rate followed a logistic function:

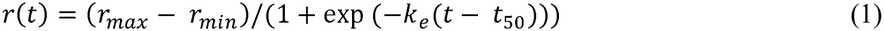

Where *r(t)* is the daily elongation rate at time *t, r_min_* and *r_max_* are the minimum and maximum elongation rates, respectively (cm day^−1^), *k_e_* controls the steepness of the logistic response, and *t_50_* is the time at which the elongation rate reaches the midpoint between *r_min_* and *r_max_*. The same temporal elongation function was applied to all root orders.

#### 2.2.2 Gravitropism

The growth direction of the axial root was updated at each time step according to a gravitropic restoring force controlled by the parameter *g_axial_*. Larger values of *g_axial_* resulted in stronger downward orientation of axial roots and, consequently, a greater concentration of root length in deeper soil layers.

#### 2.2.3 Root branching

Lateral root initiation was simulated through independent Bernoulli trials applied to eligible root segments at each daily time step. The probability that an axial-root segment produced an order-1 lateral root was defined by *p_1_*, whereas the probability that an eligible order-1 segment produced an order-2 lateral root was defined by *p_2_*. The emergence angle of order-1 lateral roots was sampled from a normal distribution with mean (θ), measured relative to the direction of the parent root.

#### 2.2.4 Simulation period and observation times

Each simulation was run for 84 days. Synthetic minirhizotron observations were extracted at 11 weekly time points: days 14, 21, 28, 35, 42, 49, 56, 63, 70, 77, and 84.

### 2.3 Model Parameters and Prior Distributions

The model has eight free parameters. Four govern root elongation dynamics (active in both Scenario 1 and 2) and four govern root system architecture (estimated in both scenarios but fixed at true values for elongation parameters in Scenario 2). Prior distributions were defined over plausible ranges informed by published rhizotron measurements of annual crops and cover crops (Table 1).

**Table 1.** Model parameters, prior types, and ranges used for Latin Hypercube Sampling.

| Parameter | Description | Prior | Range | Units |
|---|---|---|---|---|
| *r<sub>min</sub>* | Minimum daily elongation rate | Log-uniform | [0.10, 0.70] | cm day<sup>−1</sup> |
| *r<sub>max</sub>* | Maximum daily elongation rate | Log-uniform | [0.40, 2.00] | cm day<sup>−1</sup> |
| *k<sub>e</sub>* | Logistic elongation steepness | Log-uniform | [0.05, 0.40] | — |
| *t<sub>50</sub>* | Day of half-maximum elongation | Uniform | [10, 80] | days |
| *θ* | Mean lateral root emergence angle | Uniform | [40, 85] | degrees |
| *g<sub>axial</sub>* | Axial root gravitropism strength | Log-uniform | [0.01, 0.50] | — |
| *p<sub>1</sub>* | Branching probability, order 1 | Uniform | [0.05, 0.90] | — |
| *p<sub>2</sub>* | Branching probability, order 2 | Uniform | [0.00, 0.90] | — |

### 2.4 Planting Configurations

Four planting configurations were designed to represent two planting densities and contrasting spatial arrangements relevant to agricultural systems (**Fig. 1**). Rather than explicitly simulating the full spatial extent of the crop stand, which would substantially increase the computational cost of root-system simulation, each configuration was represented by a smaller repeating simulation domain. Configurations A, B, and D used a 100 cm × 100 cm horizontal domain, whereas Configuration C used a 100 cm × 80 cm horizontal domain because its selected within-row spacing could not be accommodated as an evenly distributed periodic planting pattern over a 100-cm row length. The vertical extent of the domain was 100 cm for all configurations. Soil physical and chemical properties, including soil mechanical resistance, water availability, and nutrient availability, were not explicitly represented in the model.

**Figure 1.**
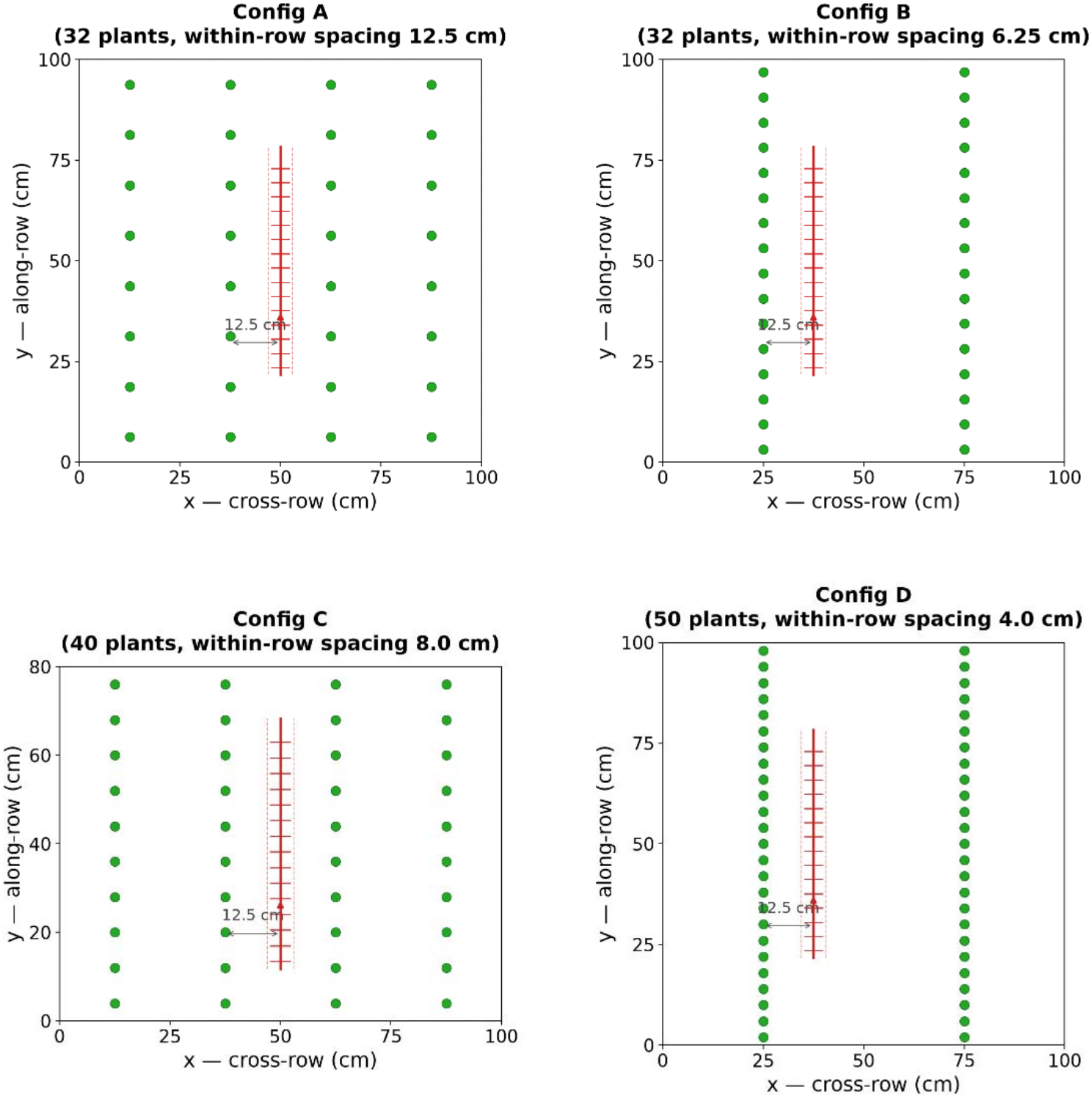
Experimental design. Four planting configurations (A, B, C, D) and minirhizotron tube geometry. Green circles indicate plant positions; the red line shows the minirhizotron tube with tick marks at each observation station. Arrows indicate tube orientation (south to north). Dashed colored lines indicate periodic boundary conditions in the along-row (y) and cross-row (x) directions. Tube geometry is shown in **Fig. S1**.

Periodic boundary conditions were applied in the horizontal plane, such that the focal simulation domain was surrounded by periodic copies in the four cardinal and four diagonal directions, forming an effective 3 × 3 arrangement of nine blocks. This approach allowed the central domain to represent a repeating unit of a larger crop stand while accounting for neighboring plants and roots in all horizontal directions without explicitly simulating the entire stand. Roots extending beyond a horizontal boundary were therefore treated as continuing into the corresponding neighboring periodic block, thereby reducing artificial edge effects while preserving the intended planting density and spatial arrangement. Plants were arranged in a regular grid of rows and columns, with four rows in Configurations A and C and two rows in Configurations B and D. The minirhizotron tube was positioned 12.5 cm from the nearest plant column in all four configurations.

### 2.5 Minirhizotron Observation Model

The minirhizotron tube was simulated as a cylindrical sensor inserted at 45° from vertical, with an 80 cm active length, 3 cm outer radius (**Fig. S1**). Fifteen imaging stations were evenly spaced along the tube at 5 cm intervals (station centers at 2.5, 7.5, …, 72.5 cm from the insertion point). At each station, four camera azimuth positions (0°, 90°, 180°, 270°) provided views in orthogonal directions perpendicular to the tube axis (**Fig. S1**). This produced a total of 15 stations × 4 azimuths = 60 spatial observation windows per sample, and 60 windows × 11 days = 660 space–time observation cells per sample.

An example of synthetic data generated by RSA model is shown in **Figure 2**. Each field-of-view (FOV) window measured 5.0 cm along the tube × 5.0 cm in arc length and was rendered at a resolution of 64 × 64 pixels. Root segments located within the 2 mm observation depth were projected onto the corresponding image plane to determine root presence within each FOV. At each FOV window and snapshot day, three quantities were extracted: (1) the total root length (cm) visible within the window, summed across all root orders and penetrating the 2 mm soil depth; (2) the mean crossing angle (°) of roots relative to the tube axis, where 0° corresponds to a root running parallel to the tube and 90° corresponds to a root running perpendicular; and (3) root presence fraction, the proportion of the 2 mm observation depth in which at least one root segment was detected, ranging from 0 (no roots) to 1 (fully occupied).

**Figure 2.**
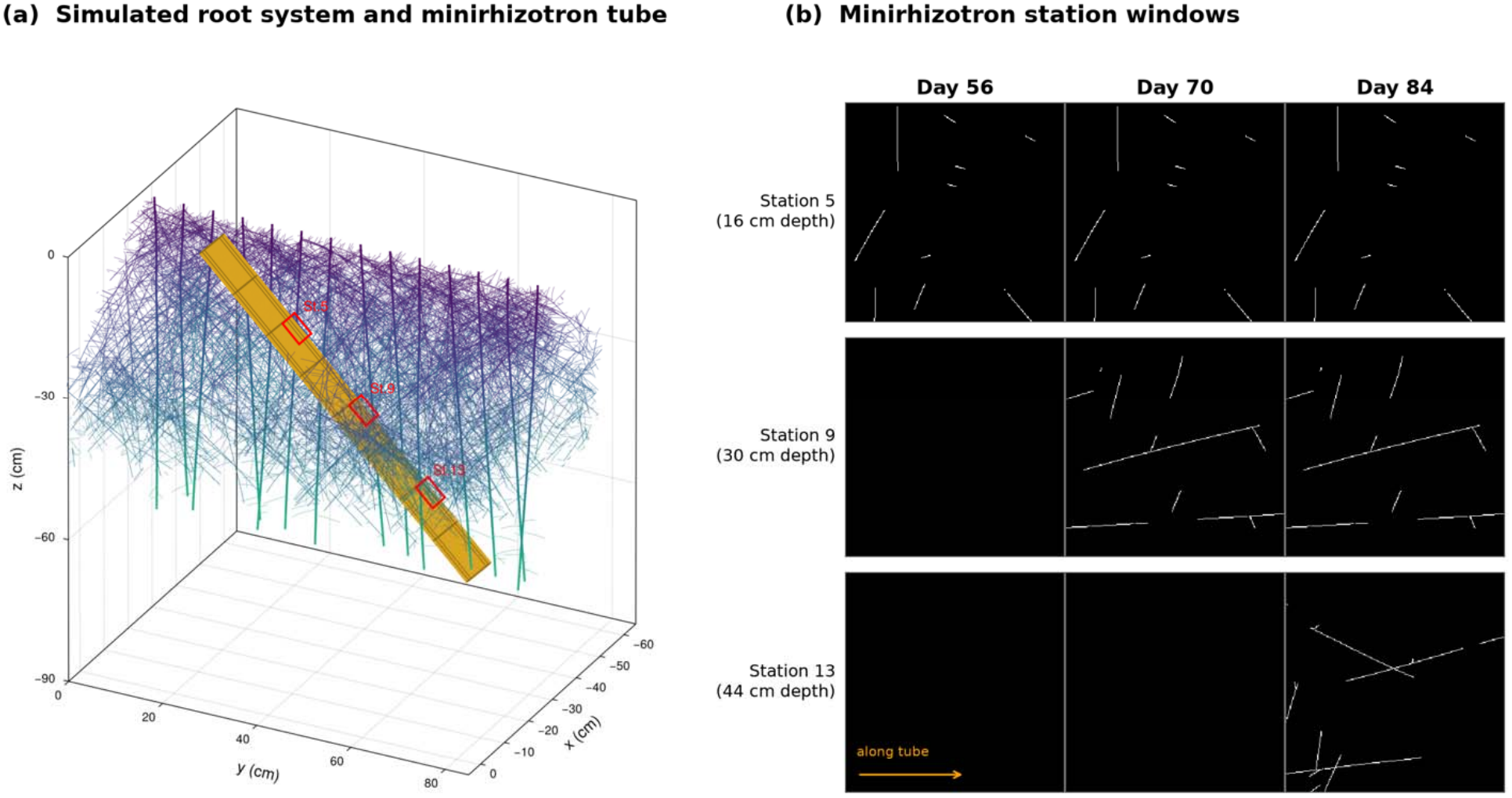
RSA and minirhizotron observation principle. (a) Example 3D RSA simulated by the RSA model for 14 plants in configuration B at day 84. (b) FOV images at successive observation stations along the minirhizotron tube (sky-facing azimuth, az = 0°), illustrating the pixel-accurate observation model used to generate training and test data.

### 2.6 Synthetic Dataset Generation

Parameter sets were drawn from the prior distributions in Table 1 using Latin Hypercube Sampling, providing stratified coverage of the parameter space. Five hundred parameter sets were generated for each planting configuration, yielding 2,000 parameter sets in total. For each parameter set, the RSA model was simulated independently *k* times using different random seeds, representing *k* independent minirhizotron observations under the same underlying root-system parameters. The corresponding FOV observations were averaged across the *k* simulations before parameter optimization. Three values of *k* were evaluated (*k =* 1, 7, and 14) to assess the effect of the number of minirhizotron observations on parameter estimation. Observation tensors had dimensions (*N*, 11, 15, 4, 3), corresponding to samples, observation times, stations along the tube, camera azimuths, and observation variables, respectively. The three observation variables were root length, crossing angle, and root presence fraction.

A substantial fraction of simulated parameter sets produced no detectable roots in any observation window across all 11 snapshot days, typically because the axial roots grew vertically away from the tube or because the planting density was insufficient to produce roots within the 2 mm observation depth of the tube. These all-zero samples were removed, resulting in 1,270 informative samples of 2,000 generated parameter sets.

### 2.7 Test Case Selection and Training Data Preparation

The synthetic dataset comprised 1,270 simulated samples in total (A: 323; B: 304; C: 316; D: 327). Twenty test cases, five from each planting configuration, were selected as calibration targets for both inverse modelling and ML-based inference. Samples were considered eligible if they passed the null-observation filter and contained at least 10 observation windows with root presence. This resulted in 268, 245, 257, and 269 eligible samples for configurations A, B, C, and D, respectively.

To ensure that the test set represented a broad range of root architectures and observation conditions, eligible samples within each planting configuration were stratified into five groups according to axial-root gravitropism (*g_axial_*), because this parameter strongly controls the downward orientation of axial roots and therefore determines the extent to which variation in branching angle (θ) and branching probabilities (*p* □ and *p* □ ) can be expressed in the observed root architecture. One test case was then selected from each group while maximizing diversity in the remaining architectural parameters (θ, *p_1_*, *p_2_*). Parameter values were normalized before calculating Euclidean distances, and samples were selected sequentially to maximize their separation from previously selected cases. This procedure yielded five test cases per planting configuration spanning both the gravitropism range and the broader architectural parameter space. The selected 20 cases were excluded from model training, leaving 1,250 candidates for ML-based inference training. Of these, samples with at least 10 observation windows with non-zero root presence averaged across *k* seeds were retained, yielding 1,133 samples for training the ML-based inference.

### 2.8 Inverse-modelling approach

Model parameters were estimated independently for each test case using the Covariance Matrix Adaptation Evolution Strategy (CMA-ES), implemented in Julia 1.10 using the CMAEvolutionStrategy.jl package. CMA-ES was selected as a derivative-free optimization method suitable for the stochastic and potentially non-linear response of the RSA model.

Before optimization, parameters assigned log-uniform prior distributions *r_min_*, *r_max_*, *k_e_*, and *g_axial_* were log-transformed, whereas parameters with uniform priors were optimized on their original scale. All parameter estimates were constrained to their predefined prior ranges (Table 1).

Because stochastic variation in root development can influence the simulated minirhizotron observations (Supplementary Methods S1), each candidate parameter set was evaluated using 12 independent RSA model simulations with different random seeds. Root-length predictions were averaged across these simulations before comparison with the corresponding target observations.

Agreement between simulated and target root-length observations was quantified using a weighted root mean squared error (RMSE):

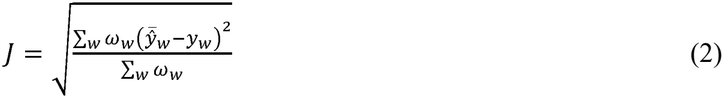

Where *y_w_* denotes the target root length in observation window *w*, and ŷ̄*_w_* is the root length predicted by the model after averaging across the 12 stochastic simulations. Windows containing observed roots were assigned a weight of 1.0, whereas windows with zero observed root length were assigned a weight of 0.1. This weighting reduced the disproportionate influence of the relatively large number of zero-root observations. The loss was calculated for each observation date and subsequently averaged across dates. CMA-ES was initialized from a common parameter set with an initial search step size of σ*_0_* = 0.10 within the unit-normalized parameter space. Each calibration was run using a fixed computational budget.

### 2.9 ML-based inference approach

As an alternative to case-specific inverse modelling, model parameters were estimated using an ML-based inference approach trained on the synthetic dataset. TabICL v2.1.1 (Qu *et al*., 2026) was used as the tabular foundation model. Whereas inverse modelling requires repeated RSA model simulations for each calibration case, the ML-based approach learns the relationship between synthetic minirhizotron observations and the underlying model parameters from the training dataset, enabling direct parameter estimation for new observations.

For each sample, the multi-seed mean minirhizotron observation tensor, comprising 11 observation dates, 15 positions along the tube, four camera azimuths, and three observation variables, was flattened into a one-dimensional vector of 1,980 features (11 × 15 × 4 × 3). Four additional one-hot encoded binary variables representing the planting configurations (A–D) and eight planting-geometry covariates (i.e., row spacing, within-row spacing, planting density, box depth, tube horizontal position, tube-to-nearest-row distance, number of rows, and plants per row) were included, resulting in a total of 1,992 input features. Input features were standardized using the mean and standard deviation calculated from the training dataset.

Separate TabICL regression models were fitted for each of the eight RSA model parameters using the 1,198 training samples retained after quality filtering and exclusion of the test cases. The preprocessing parameters derived from the training dataset were subsequently applied to the test data to ensure consistent feature transformation during inference.

### 2.10 Statistical analysis and evaluation of parameter and structural recovery

Parameter recovery was quantified as the coefficient of determination (R^2^) between the 20 true and estimated parameter values across test cases, evaluated separately for each parameter. Meanwhile, parameter estimation accuracy alone does not fully describe how well the resulting root system architecture is reproduced, because similar parameter errors may lead to different spatial root distributions. We therefore complemented parameter-level evaluation with a direct comparison of the 3D root architectures generated from the estimated and true parameter values.

Root systems at simulation day 84 were aggregated onto a regular 5 cm voxel grid in three spatial dimensions. For each voxel, root length density (RLD, cm cm^−3^) and mean root inclination relative to the vertical direction (°) were calculated. Root length density is defined as the total root segment length within the voxel divided by the voxel volume (5 cm × 5 cm × 5 cm = 125 cm^3^). Root inclination was calculated as the length-weighted mean of arccos(|Δz/L|) within each voxel, where Δz is the vertical displacement of a root segment and *L* is its three-dimensional length; 0° indicates a vertically oriented segment and 90° a horizontal segment. Predicted root architectures were generated using the parameters estimated by each inference method, whereas reference architectures were generated using the corresponding true parameter values.

To account for stochastic variation in root growth and branching, both predicted and reference architectures were simulated using 12 independent random seeds, and the resulting spatial distributions were averaged before evaluation. The choice of 12 simulations was supported by the seed-convergence analysis described in Supplementary Methods S1.

Both root length density and mean root segment inclination from the vertical direction were assessed using a Skill Score (SS) analogous to the Nash–Sutcliffe efficiency:

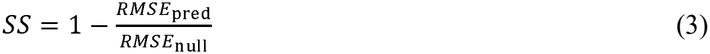

Where *RMSE_pred_* is the root mean square error between the predicted and reference spatial distributions, and *RMSE_null_* is the corresponding error obtained when the global mean of the reference distribution is assigned to all grid cells. A Skill Score of 1 indicates perfect agreement with the reference architecture, 0 indicates performance equivalent to the null model, and values below 0 indicate poorer agreement than the null model. Skill Scores were calculated separately for root length density (SS_RLD_) and root inclination (SS_incl_). SS_incl_ therefore describes how well the calibrated root system reproduces the spatial pattern of root orientation, which is influenced by parameters including θ and *g_axial_*.

To assess equifinality in the inverse-modelling approach, we examined the relationship between the final CMA-ES objective value (see section 2.8) and the structural skill scores (SS_RLD_ and SS_incl_) across all 20 test cases for both scenarios. If the optimizer consistently converges to parameter combinations that closely match the minirhizotron observations while differing substantially from the true generating parameters, no positive association between observation-level fit and structural reconstruction quality would be expected.

## 3. Results

### 3.1 Parameter recovery

Parameter recovery was evaluated separately for each parameter (**Fig. 3** for Scenario 1, **Fig. 4** for Scenario 2). In both scenarios at *k* = 7, the ML-based inference approach achieved positive R_2_ for all parameters, whereas the inverse-modelling approach returned negative R_2_ for most parameters. Among the architectural parameters shared by both scenarios, gravitropism strength (*g_axial_*) and first-order branching probability (*p*_1_) were best recovered by the ML-based inference approach (R_2_ = 0.55 and 0.63 in Scenario 2) (**Fig. 4**), consistent with their direct influence on the number and depth of roots reaching the observation volume. Lateral root emergence angle (θ) remained weakly identified in both scenarios (R_2_ ≤ 0.21) (**Figs. 3–4**), and providing the true elongation parameters in Scenario 2 did not improve its recovery (**Fig. 4**). This indicates that the limited identifiability of θ is intrinsic to the 2D projection geometry of the minirhizotron tube and cannot be resolved by reducing the dimensionality of the search space alone. Among the elongation parameters estimated in Scenario 1 at *k* = 7 (**Fig. 3**), the maximum elongation rate (*r*_max_) was most strongly identified by the ML-based inference approach (R^2^ = 0.80), whereas the logistic steepness (*k*_e_) was poorly recovered by both methods (R^2^ = 0.25 for ML-based inference; R_2_ = 0.11 for inverse-modelling approach). The inverse-modelling approach performed especially poorly on *r*_min_ (R_2_ = −1.73), indicating that minimum elongation rate is highly equifinal with the architectural parameters when estimated simultaneously.

**Figure 3.**
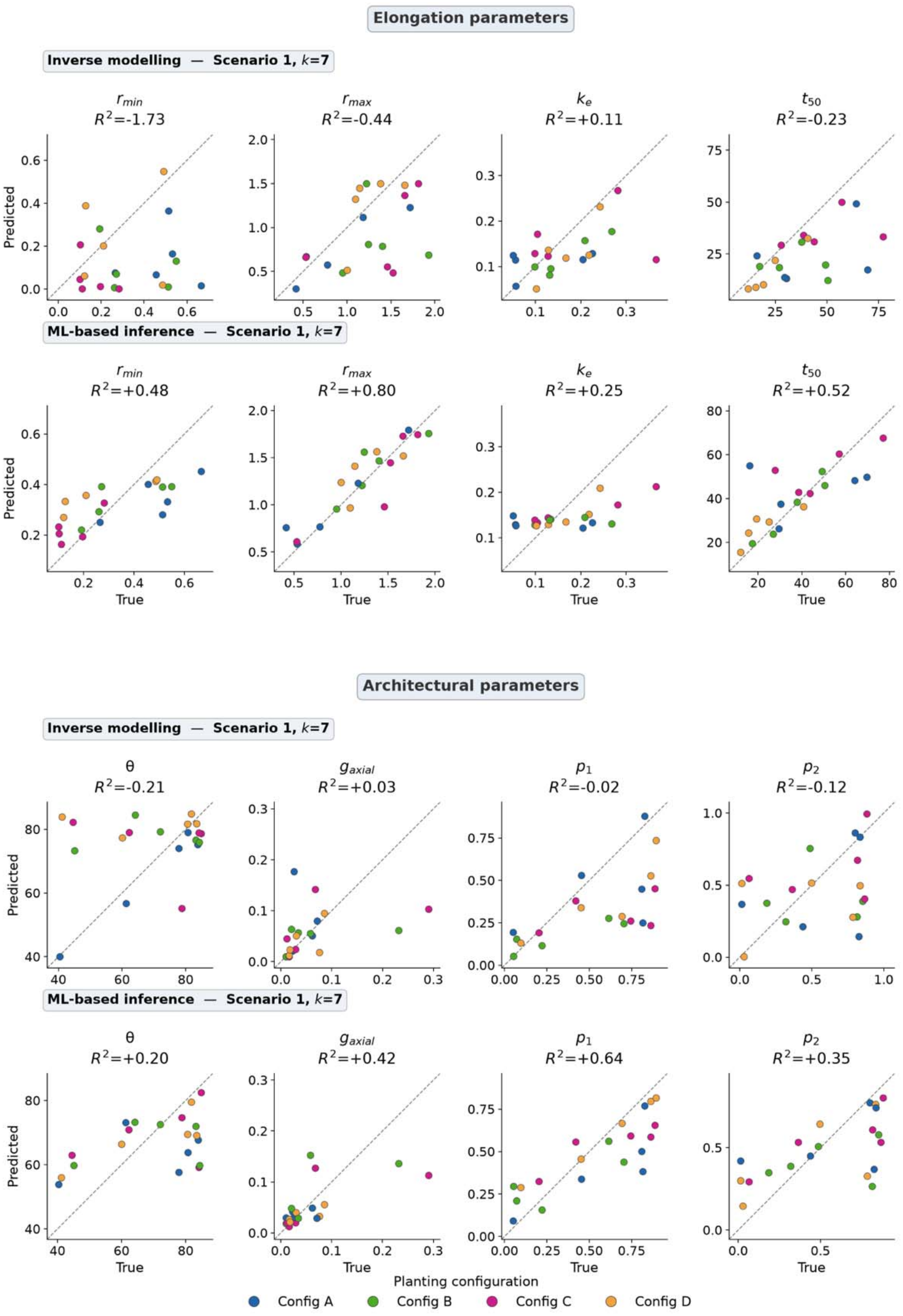
Parameter recovery for Scenario 1 (all eight parameters unknown), *k* = 7 observation seeds. Each panel shows predicted versus true parameter values for the N = 20 test cases, colored by planting configurations. The dashed line is the 1:1 reference line; *R*^2^ is annotated on each panel. Upper block: elongation parameters (*r*_min_, *r*_max_, *k*_e_, *t*_50_). Lower block: architectural parameters (θ, *g*_axial_, *p*_1_, *p*_2_).

**Figure 4.**
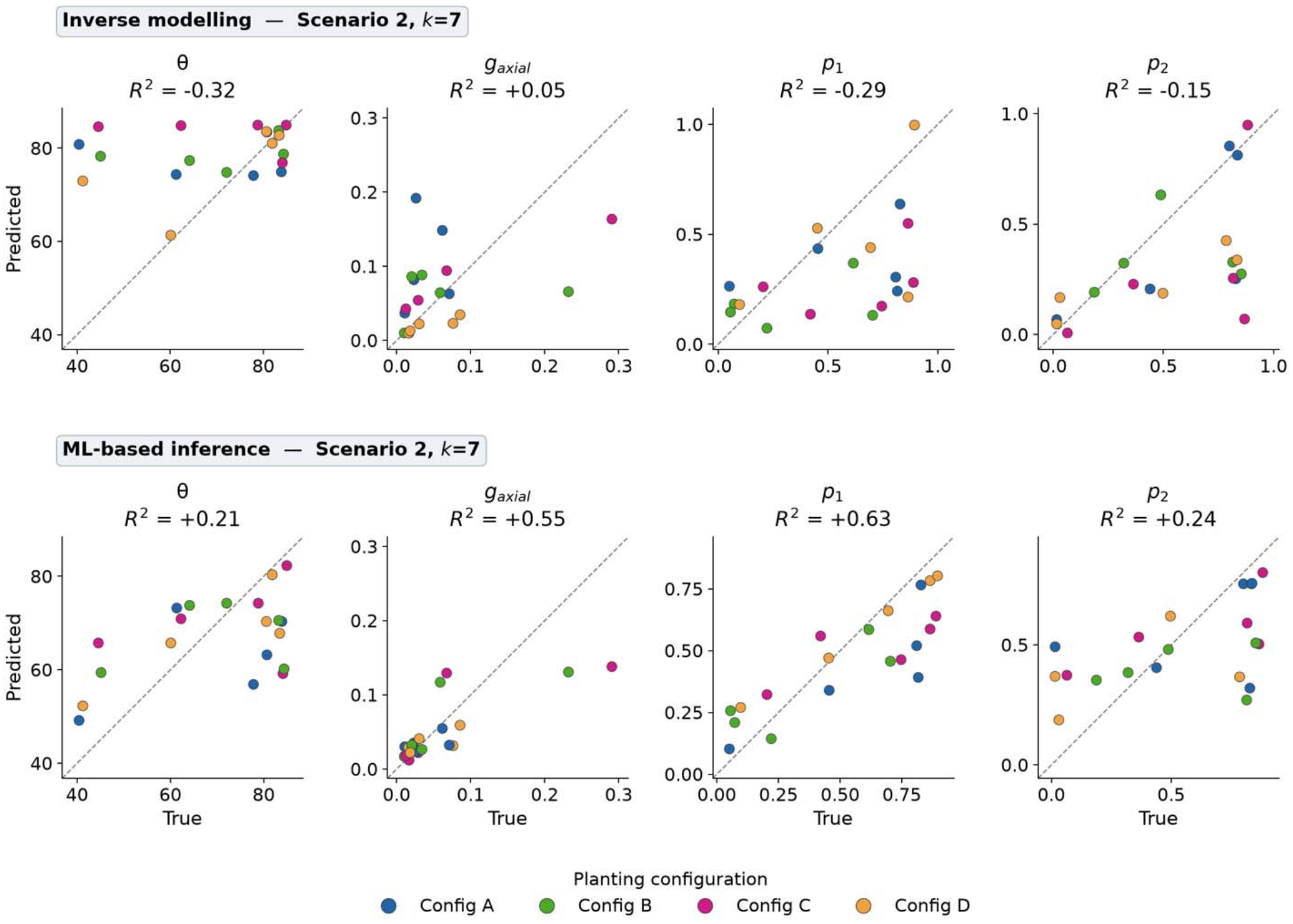
Parameter recovery for Scenario 2 (elongation parameters fixed at true values; four architectural parameters estimated), *k* = 7 observation seeds. Layout and color coding follow Fig. 3.

The effect of observation seed count on parameter recovery was parameter-dependent (**Figs. S3–S5**). For the inverse-modelling approach, parameter-level R^2^ remained near zero or negative across all *k* values. Meanwhile, for the ML-based inference approach, the architectural parameter p was effectively unidentifiable at *k* = 1 (R^2^ ≈ 0 in both scenarios) but recovered strongly at *k* ≥ 7 (R^2^ ≈ 0.63–0.67), suggesting that first-order branching probability requires averaging multiple stochastic realizations to produce a consistent signal. Elongation parameters estimated in Scenario 1 showed little *k*-dependence (R^2^ within ±0.1 across *k*), consistent with elongation patterns being less sensitive to single-seed branching stochasticity. The lateral root emergence angle θ remained poorly identified regardless of *k* (R^2^ ≤ 0.33), confirming that its limited identifiability is intrinsic to the observation geometry rather than a sampling artefact.

### 3.2 Structural recovery of RSA

On SS_RLD_, the two methods showed scenario-dependent differences (**Fig. 5**). In Scenario 1, inverse-modelling approach outperformed ML-based inference approach regardless of *k* values. In Scenario 2, the two methods showed comparable SS_RLD_ at *k* = 7 (inverse modelling: 0.123; ML-based inference: 0.093), while at *k* = 14 the ML-based inference approach gained an advantage (0.211 vs. 0.142). The ML-based inference approach outperformed inverse-modelling approach on SS_incl_ in both scenarios across all *k*. Although the inverse-modelling approach achieved positive SS_incl_ across all replication levels in both scenarios, its performance remained consistently lower than that of the ML-based inference approach.

**Figure 5.**
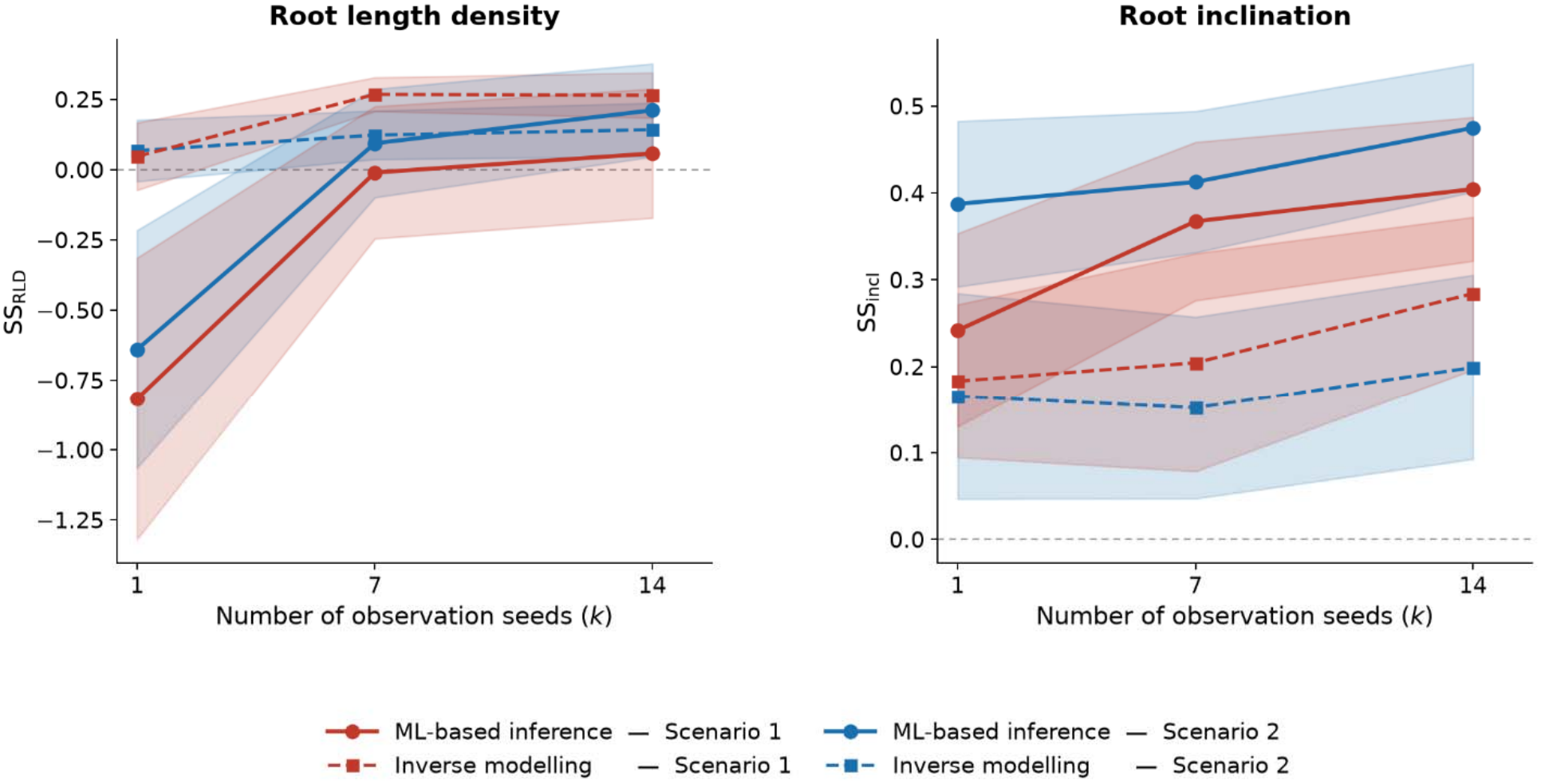
Effect of the number of replicate observation seeds (*k*) on 3D structural recovery of root systems. Skill score for root length density (SS_RLD_) and root inclination (SS_incl_) are shown as a function of *k* = 1, 7, 14 for the inverse-modelling approach (dashed lines) and the ML-based inference approach (solid lines) under Scenario 1 (all eight parameters unknown; red) and Scenario 2 (elongation parameters fixed at true values; blue). Shaded bands indicate ±1 standard error across the 20 test cases. The horizontal short-dashed line at SS = 0 marks the null-predictor baseline; values above zero indicate reconstruction better than the null predictor.

Both methods improved with increasing *k* across most conditions (**Fig. 5**). The benefit was most pronounced for the ML-based inference approach on SS_RLD_, which increased from strongly negative at *k* = 1 (Scenario 1: −0.817; Scenario 2: −0.641) to positive at *k* = 7 and 14. At *k* = 1, a single stochastic realization introduces high spatial variance into the averaged observation tensor (mean CV = 85.5% at *k* = 1; see Supplementary Methods S1 and **Fig. S2**), substantially reducing the informativeness of the input features. Averaging seven replicate observations reduced this variance (mean CV = 32.3%), enabling the ML-based inference approach to identify consistent spatial patterns in the data. The SS_incl_ series showed smaller but consistent increases with *k* (Scenario 2 ML-based: 0.387 → 0.413 → 0.475), as the root inclination signal might be less sensitive to single-seed branching stochasticity than root length density.

### 3.3 Relationship between observation fit and structural recovery

The relationship between observation-level fit and structural reconstruction quality was evaluated as shown in **Figure 6**. Across all *k* values and both scenarios, cases with the lowest *J_best_* (i.e., the closest minirhizotron fit) spanned the full range of SS_RLD_ and SS_incl_, including strongly negative values. Conversely, cases with higher *J_best_* were not systematically associated with poorer structural recovery. This absence of a meaningful positive trend between observation fit and structural skill was consistent across both scenarios and all three *k* values, indicating that equifinality is not resolved by increasing the number of replicate observations. These results confirm that minimizing the minirhizotron objective does not guarantee structurally accurate 3D root reconstruction, as multiple parametrically distinct solutions can produce tube observations that closely match the target while generating substantially different RSA.

**Figure 6.**
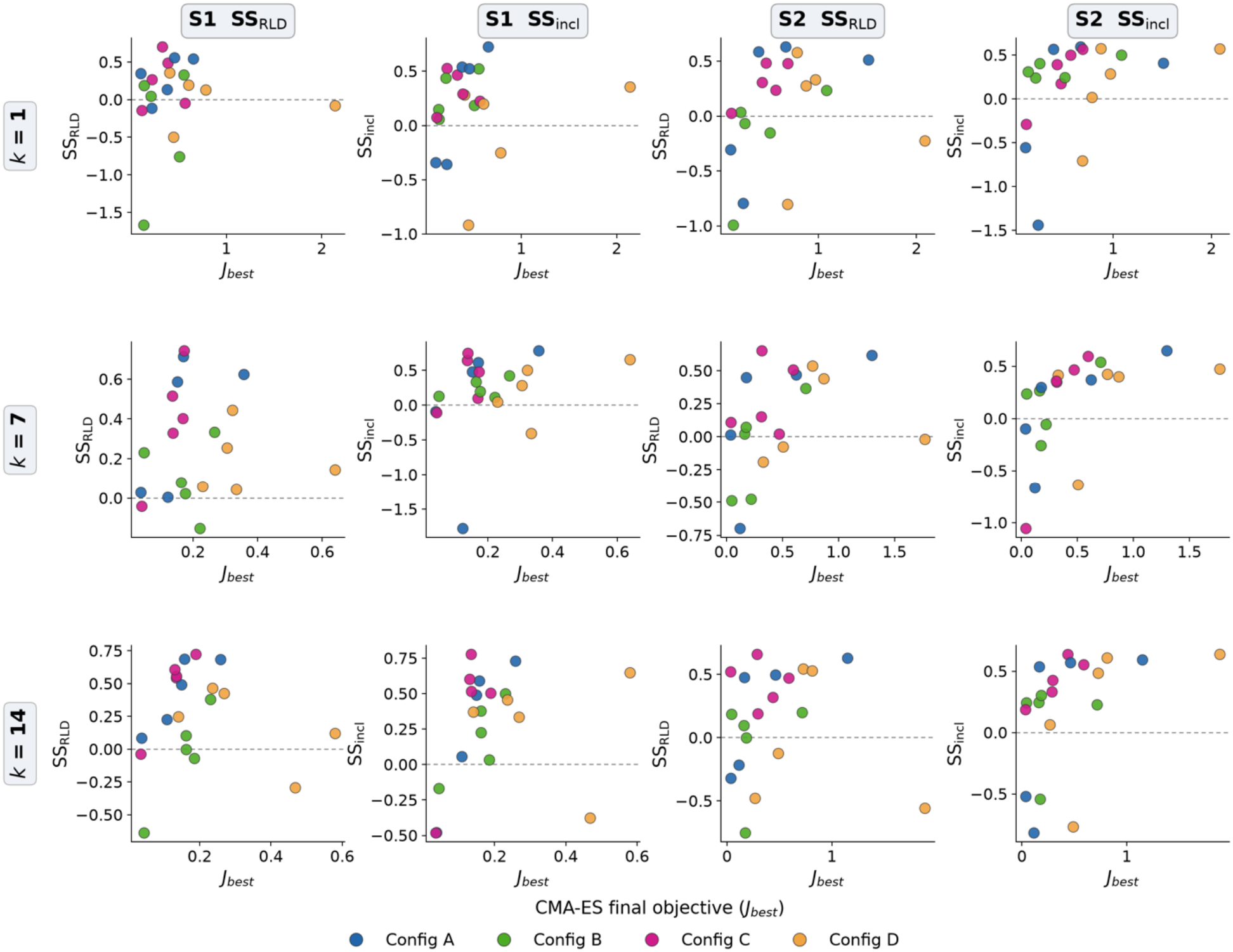
Equifinality in the inverse-modelling approach: relationship between the CMA-ES final objective value (*J*_best_) and 3D structural skill scores (SS_RLD_, left columns; SS_incl_, right columns) across the 20 test cases, for *k* = 1 (top row), *k* = 7 (middle row), and *k* = 14 (bottom row). Results are shown separately for Scenario 1 (all parameters unknown; left two columns) and Scenario 2 (elongation fixed; right two columns). Points are colored by planting configuration (A, B, C, D).

Wide-row configurations (B and D) tended to cluster at lower *SS*_RLD_ values than narrow-row configurations (A and C). When averaged across the five test cases per configuration, configuration B showed negative mean SS_RLD_ in 5 of 6 *k*-by-scenario combinations, with the only exception at *k* = 7 in Scenario 1 (+0.10), indicating that structural recovery was on average below the null predictor for this configuration. Configurations A and C showed positive mean SS_RLD_ that generally increased with *k*; configuration C showed a small dip at *k* = 7 in Scenario 2 before recovering to the highest values observed at k = 14. Configuration D was intermediate, with mean SS_RLD_ near zero at *k* = 1 in both scenarios and rose to approximately 0.19 in Scenario 1 at *k* = 7 and 14, while remaining near zero across all *k* in Scenario 2.

## 4. Discussion

### 4.1 Complementarity of the two calibration approaches and equifinality

This study assessed how accurately parameters for mechanistic RSA model and resultant 3D root system architecture can be reconstructed from minirhizotron observations using the inverse-modelling and ML-based inference approaches. The inverse-modelling and ML-based inference approaches showed consistent differences in parameter recovery. Under Scenario 2, the ML-based approach recovered all four architectural parameters with positive R² (θ: +0.21, *g_axial_*: +0.55, p □ : +0.63, p □ : +0.24), whereas the inverse-modelling approach returned negative or near-zero R² for all four (θ: −0.32, *g_axial_*: +0.05, *p* □ : −0.29, *p* □ : −0.15) (**Fig. 4**). That the inverse-modelling approach failed even in Scenario 2, where the parameter search was restricted to four architectural unknowns, indicates that the limitation is primarily one of structural equifinality: multiple combinations of branching angle, gravitropism, and branching probabilities can produce minirhizotron cross-sectional signals that are effectively indistinguishable under the observation model. This is consistent with Morandage *et al*. (2019), who showed that parameters of first-order lateral roots—including branching angle and lateral branching density, analogous to our θ, *p* □ and *p* □ —have substantially lower sensitivity to aggregated field root observations than primary root parameters, and that correlated parameter pairs such as insertion angle and gravitropism can generate equifinal solutions in observation space. Similarly, Morandage *et al*. (2021) found that Bayesian inversion from soil coring data reliably recovered primary root parameters but consistently failed to constrain first-order lateral root parameters because of parameter compensation in the likelihood surface.

Further evidence for this interpretation is provided by the absence of a consistent positive relationship between *J_best_* and SS_RLD_ or SS_incl_ (**Fig. 6**). Parameter combinations that produced good fits to the minirhizotron observations could nevertheless generate 3D root architectures that differed substantially from the true root architecture, demonstrating that a low observation-space residual does not guarantee accurate structural recovery. This demonstrates that a low observation-space residual does not necessarily imply accurate recovery of either the underlying parameters or the full 3D structure. Rather than reflecting a failure of the optimization algorithm itself, this behavior arises from the limited information content of a 2D cross-sectional observation relative to the dimensionality of the RSA model parameter and structural space. Different combinations of elongation, branching and gravitropism can therefore compensate for one another while producing similar root-density patterns along the minirhizotron tube.

The ML-based inference approach partly circumvented this problem, achieving higher R² for all architectural parameters than the inverse-modelling approach (**Figs. 3–4**). Nevertheless, θ remained poorly recovered by both methods (R² ≤ +0.21). This likely reflects a geometric constraint inherent to the observation system: crossing angles visible in a minirhizotron cross-section do not uniquely represent the true 3D branching angle, leaving structurally limited information about θ regardless of the inference method used. The two approaches therefore retain distinct and complementary value. The ML-based approach provides more reliable estimates of identifiable parameters, particularly branching probabilities and gravitropism when elongation parameters are known. In contrast, the inverse-modelling approach generates explicit 3D root architectures that are consistent with the observed minirhizotron signal, which can be useful for structural visualization and as inputs to root–soil interaction models. However, because multiple parameter sets can produce similarly good observation-space fits, parameters recovered through the inverse-modelling approach should not be interpreted as unique estimates of the underlying biological parameters without independent validation. Likewise, reconstructed architectures should be regarded as observation-consistent realizations rather than uniquely determined representations of the true root system.

### 4.2 Effect of replicate observation number on parameter and structural recovery

Both methods showed sensitivity to the number of replicate observation seeds (*k*). For the ML-based inference approach under Scenario 1, parameter recovery for branching probability of first-order roots (p □) was near zero at *k* = 1 and improved substantially by *k* = 7 (*R*² = 0.64) (**Figs. 3** and **S3**), consistent with the convergence analysis showing that the signal stabilized by *k* = 7 under the conditions examined here (**Fig. S2**). This sensitivity reflects the stochastic nature of root system development: small differences in architectural parameters produce highly variable root layouts across simulation seeds, and a single-seed observation conflates parameter-driven signal with stochastic noise. The ML-based approach was particularly vulnerable to this noise at *k* = 1, likely because TabICL matches features directly to parameters and is therefore susceptible to stochastic fingerprints that are not representative of the true parameter values. Averaging across multiple seeds suppresses this noise and stabilizes the input feature vector, enabling more reliable inference. These results highlight the importance of using sufficient replicate observation seeds in minirhizotron-based RSA model calibration: a single seed was demonstrably insufficient for stable inference, and performance improved substantially with greater replication. The appropriate number of replicates in practice will depend on the stochastic variability of the root system under study and the parameters of interest. This finding is consistent with Rewald and Ephrath (2013), who reported that the number of minirhizotron tubes required depends on root system variability, with approximately eight tubes needed for root length density estimation and ≥12 tubes in more heterogeneous or experimentally manipulated systems.

### 4.3 Effect of planting configuration on structural recovery

Planting configuration had a pronounced effect on 3D structural recovery. Wide-row configurations (B and D) showed systematically lower structural skill scores than narrow-row configurations (A and C) (**Fig. 6**). This pattern was consistent across both scenarios and all three k levels. In wide-row planting, the minirhizotron tube sits within a larger inter-row gap and therefore samples roots predominantly from the nearest plant rather than receiving contributions from both neighboring rows. The resulting observation is sparser and less representative of the bulk 3D root volume, allowing substantially different RSA to produce similar cross-sectional signals.

Notably, parameter recovery showed no analogous systematic pattern across planting configurations (**Figs. 3–4** and **S3–5**). The contrast between parameter recovery and structural reconstruction supports a geometric interpretation: wide-row configurations primarily reduce how representative the minirhizotron cross-section is of the entire 3D root system rather than systematically reducing the information available about individual model parameters. Minirhizotron placement relative to plant rows is therefore a critical experimental-design consideration for studies aiming at structural reconstruction, with narrow-row arrangements or tube positions closer to the plant base likely to provide more informative observations.

### 4.4 Limitations and future work

Several limitations of this study should be noted. First, the evaluation was conducted on synthetic data generated by the same RSA model used for calibration, avoiding model-observation mismatch that would be present with real experimental data. The method comparison therefore reflects best-case performance under idealized conditions, and performance on real minirhizotron images with annotation uncertainty may differ. In addition, real minirhizotron datasets commonly exhibit statistical complexities—including doubly repeated measures in space and time, non-normality, high proportions of zeros, and the modifiable areal unit problem (Riley and Santen, 2025)—that are absent from the synthetic evaluation presented here and may affect both methods differently when applied to field data. Second, branching angle (θ) is not independently measurable from minirhizotron cross-sections without destructive sampling, and its poor recovery across both methods may reflect this fundamental observational limit rather than a methodological shortcoming. However, the importance of accurately recovering individual architectural parameters depends on the intended application of the reconstructed RSA. For example, when estimating water and nutrient acquisition, accurate reconstruction of rooting depth and spatial root length density may be more relevant than precise estimation of individual branching angles. Poor recovery of branching angle may therefore not necessarily compromise the functional utility of the reconstructed RSA if the spatial distribution of roots is adequately reproduced. This possibility warrants further investigation by coupling reconstructed RSA with models of soil resource acquisition. Third, this study evaluated three replicate levels (*k* = 1, 7, 14) motivated by the convergence analysis, but the optimal number for real experimental workflows will depend on root system variability and logistical constraints specific to the crop and growth stage.

Future work should examine performance on real minirhizotron data. Extending observations to more frequent time-points may improve recovery of dynamic parameters such as elongation rates. Recent high-frequency minirhizotron studies have demonstrated that root elongation dynamics respond to water stress at sub-daily timescales (Nair *et al*., 2026), suggesting that time-series-aware calibration could in principle incorporate phenotypic plasticity in elongation parameters under abiotic stress. The experimental design could also be optimized to improve parameter identifiability. Increasing the number or spatial distribution of observation tubes or varying their spatial positions (e.g., parallel to the row direction both under and between the rows, and perpendicular to the row direction from the lateral side of the plot) and inclination angles may reduce equifinality by sampling a wider cross-section of the root volume. However, such modifications would not necessarily overcome the geometric ambiguity associated with estimating true 3D branching angles from 2D observations. Complementary measurements of architectural traits obtained through destructive root sampling or non-destructive 3D imaging under controlled conditions could provide additional constraints on model parameterization. Experimental designs combining minirhizotron observations with periodic destructive sampling at key growth stages, such as soil coring at different depth indicating the root length density and biomass, may therefore provide a more practical route toward comprehensive RSA model calibration in field phenotyping contexts. Finally, combining the two approaches through a warm-start strategy, in which ML-based inference initializes the optimization search of the inverse-modelling approach in a manner analogous to warm-starting strategies demonstrated for evolutionary algorithms (Nomura *et al*., 2021), remains a promising direction for improving both efficiency and accuracy. Quantifying uncertainty in the recovered parameters, for example through ensemble ML inference or quantile prediction as natively supported by TabICL (Hollmann *et al*., 2025), would enable more robust interpretation and downstream use of the calibrated models (Malchow and Hartig, 2026). More broadly, model-based RSA reconstruction could extend the value of non-destructive root phenotyping under field conditions. Integrating minirhizotron observations with aboveground plant, soil, and weather data could improve our understanding of root phenotypic plasticity, root–shoot relationships, and belowground competition and complementarity in agricultural systems.

## 5. Conclusions

This study showed that ML-based inference can recover several root architectural parameters from minirhizotron observations more reliably than conventional inverse modelling, particularly when elongation parameters are known. However, conventional inverse modelling achieved more accurate reconstruction of root length density when elongation parameters were unknown (Scenario 1). These findings suggest that the relative merits of the two approaches depend on the availability of prior knowledge and whether the primary objective is parameter recovery or structural reconstruction. Branching angle remained poorly identifiable, and the results of inverse modelling showed substantial equifinality, such that a close fit to the minirhizotron observations did not necessarily result in accurate reconstruction. Increasing the number of replicate observations improved recovery, while wide-row planting configurations reduced structural reconstruction accuracy. These findings highlight the complementary strengths of the two calibration approaches and the importance of distinguishing between parameter recovery and structural reconstruction. Minirhizotron-based RSA model calibration therefore appears most useful when combined with replicated observations, complementary measurements, and an observation geometry that better represents the 3D root system. These findings provide a basis for designing future root phenotyping experiments according to the root developmental processes and spatial root traits of interest.

## CRediT authorship contribution statement

**Takashi S. T. Tanaka**: Conceptualization, Methodology, Software, Visualization, Writing - original draft, writing – review and editing. **Marco Lombardi**: Conceptualization, Methodology, Writing – review and editing. **Eusun Han**: Conceptualization, Methodology, Writing – review and editing

## Data availability

The scripts used for synthetic dataset generation, test case selection, and result aggregation are available at https://github.com/takashi2024/root-fspm-minirhizotron.

## Use of generative AI in software development

Claude Code (Anthropic, version 2.1.332) was used to assist with code development, implementation, debugging, and refinement of the RSA model. The authors reviewed and verified the generated code and take responsibility for the model implementation.

