## Supplementary Material for "Can three-dimensional root architecture be reconstructed from minirhizotron observations?"

### Supplementary materials

**Supplementary Method S1** Assessment of stochastic variability and seed averaging

The FSPM includes stochastic processes in root development, particularly lateral-root initiation, such that simulations with identical parameter values but different random seeds can produce different root architectures. This variability also propagates to the simulated minirhizotron observations, because stochastic differences in root growth and branching affect whether and where roots intersect the observation volume.

We quantified the effect of stochastic variability on simulated root-length observations and assessed how averaging across independent simulations reduced this variability. The coefficient of variation (CV) of mean root-length observations was evaluated as a function of the number of independent stochastic realizations ($k$) across 1,270 informative samples (**Fig. S1**). For a single realization ($k = 1$), the mean CV was 85.5 ± 59.3% (mean ± SD across samples). Averaging seven independent realizations reduced the mean CV to 32.3 ± 22.4%, while averaging 14 realizations further reduced it to approximately 23%. Extrapolation of the convergence relationship indicated that approximately 74 independent realizations would be required to reduce the mean CV below 10%, which was computationally impractical for generation of the full synthetic dataset.

Based on this analysis, $k = 1$, 7, and 14 were selected to represent progressively increasing levels of observational replication. In the context of the synthetic experiment, $k$ represents the number of independent minirhizotron observations simulated under the same underlying model parameters, with the corresponding observations averaged before parameter estimation. Thus, these three levels allowed us to evaluate how increasing observational replication and reducing stochastic variability affected parameter recovery.

A separate convergence assessment was conducted for the post-calibration structural evaluation. Based on the stability of the spatial root-system metrics with increasing numbers of stochastic realizations, 12 independent simulations were used to generate both predicted and reference root architectures. This provided a compromise between reducing stochastic variability in the structural metrics and maintaining a feasible computational cost.

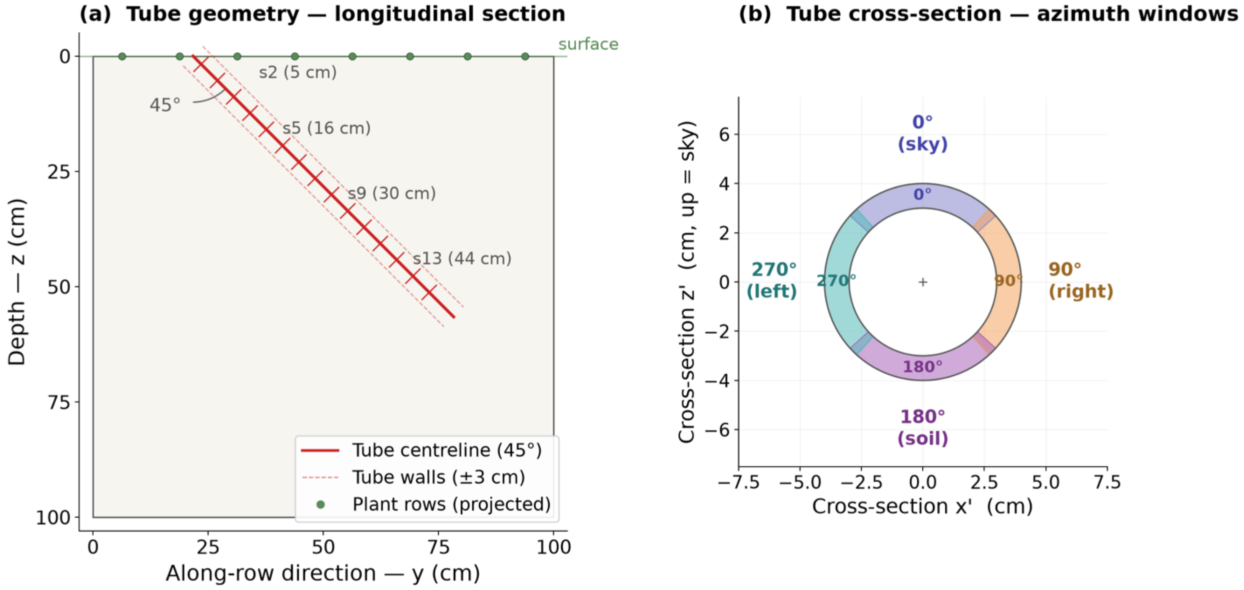


**Figure S1.** Minirhizotron tube geometry. **(a)** Longitudinal cross-section in the y–z plane showing the tube installed at 45° from vertical. Observation station positions are annotated with their station index and depth below the soil surface. Plant row positions are shown as green circles on the surface. **(b)** Azimuthal cross-section of the tube showing the four 95.4°-wide imaging windows at 0° (sky side), 90° (right), 180° (soil side), and 270° (left). Inner and outer circles correspond to the inner wall (radius 3 cm) and outer wall (radius 4 cm) of the tube, respectively.

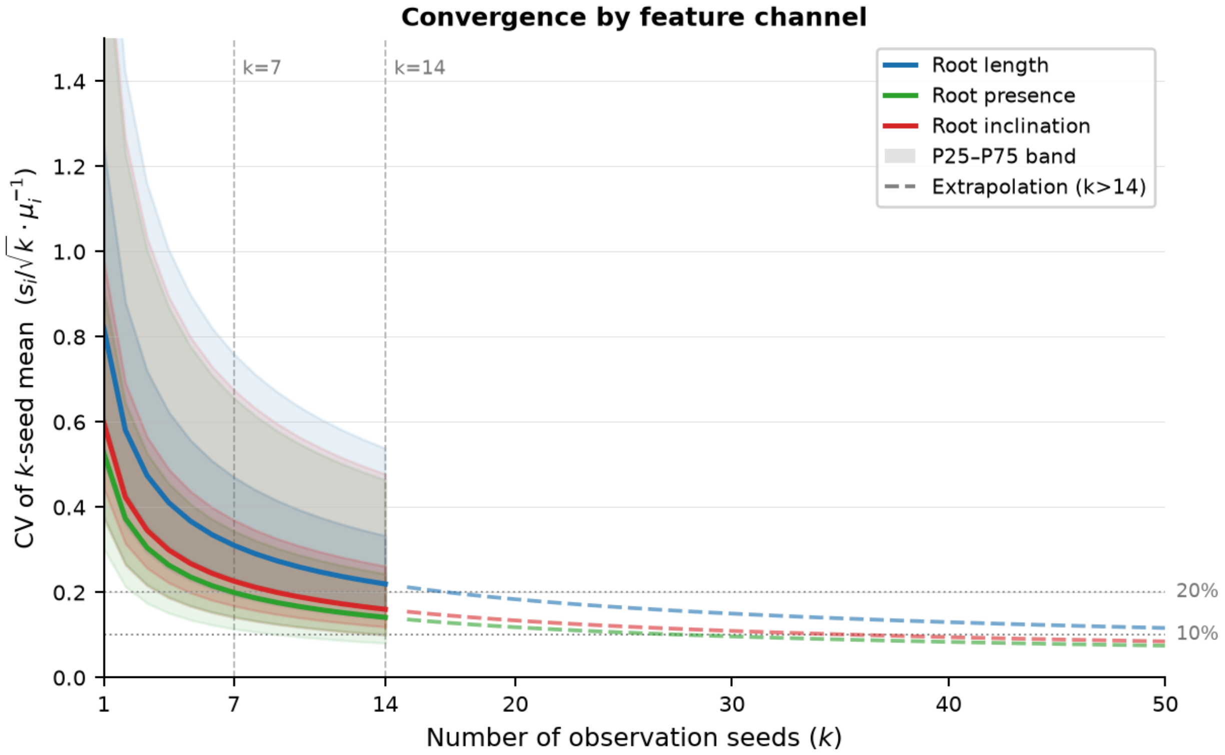


**Figure S2** Convergence of the k-seed averaged observation with increasing number of replicate seeds (k). The coefficient of variation (CV) of the k-seed mean, defined as $s_i/(\sqrt{k} \cdot \mu_i^{-1})$ where $s_i$ and $\mu_i$ are the standard deviation and mean across seeds for feature i, quantifies the remaining stochastic noise in the averaged observation. CV averaged across three feature channels (root length, root presence, and root inclination) over all N = 1,270 training samples; the shaded band shows the P25–P75 range across samples. Dashed lines indicate extrapolation beyond the observed range ($k > 20$). Vertical dashed lines mark $k = 7$ and $k = 14$. Horizontal dotted lines indicate 10% and 20% CV thresholds.

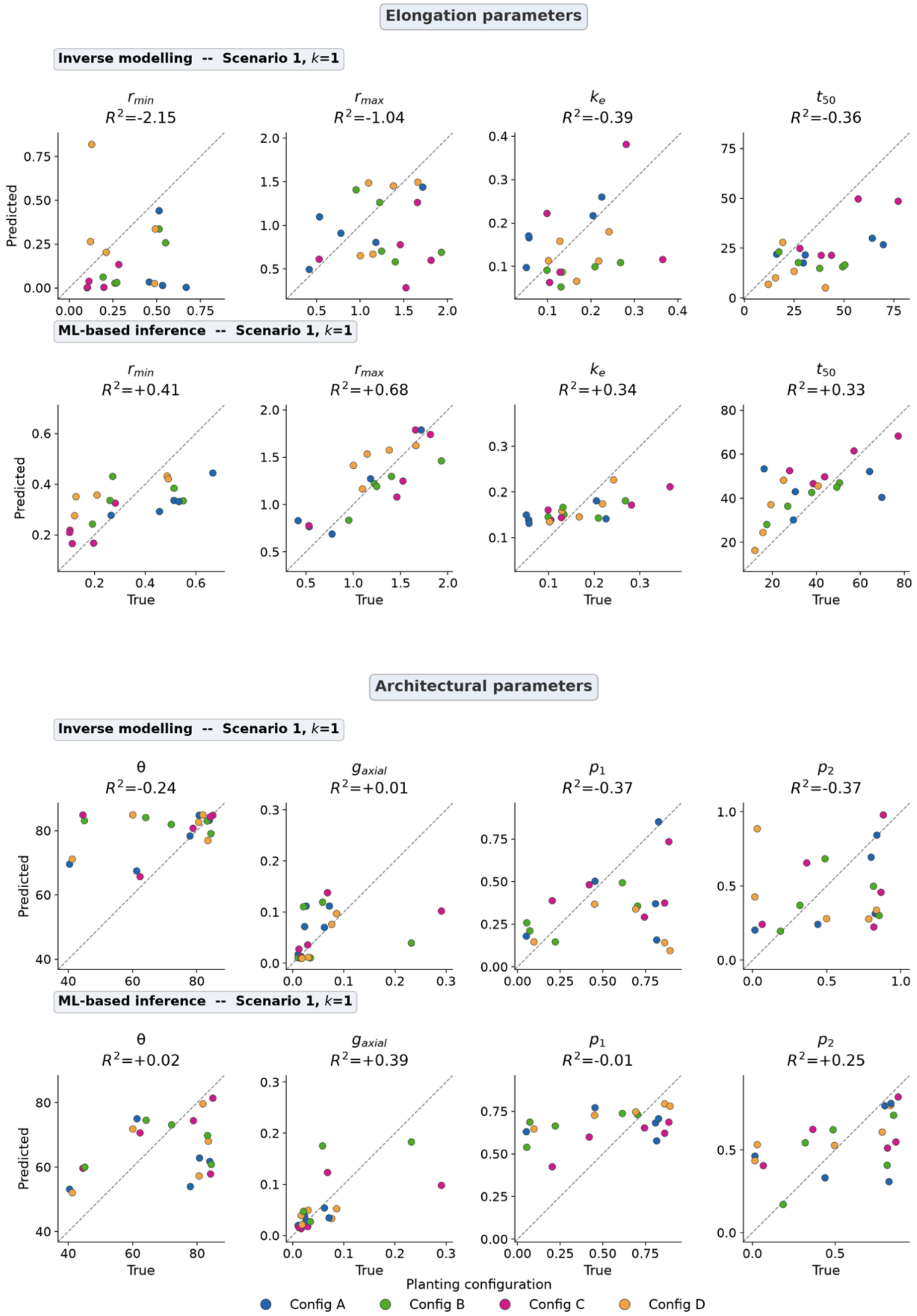


**Figure S3.** Parameter recovery for Scenario 1 (all eight parameters unknown) at $k = 1$. Layout and colour coding follow **Fig. 3**.

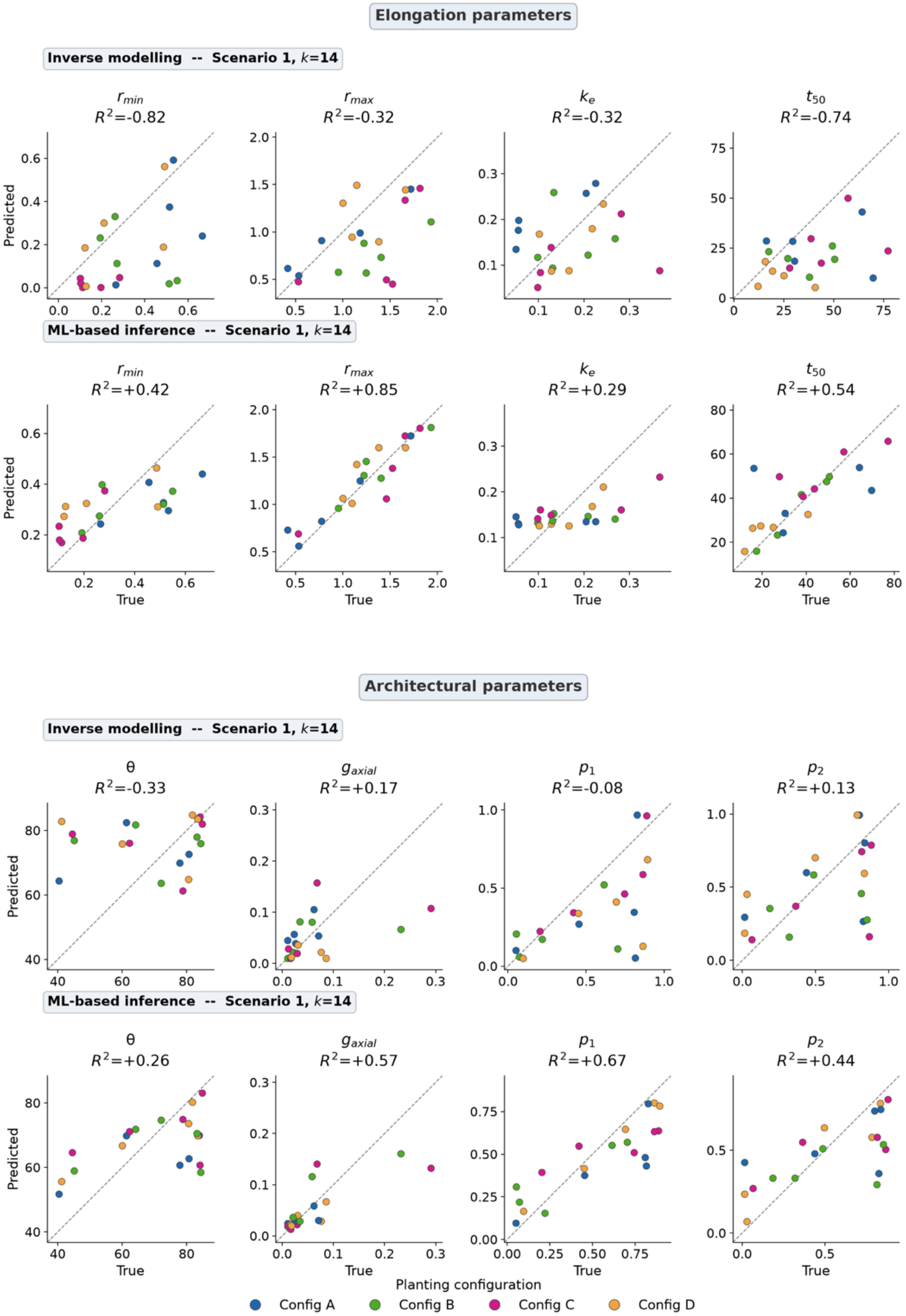


**Figure S4.** Parameter recovery for Scenario 1 (all eight parameters unknown) at $k = 14$. Layout and color coding follow **Fig. 3**.

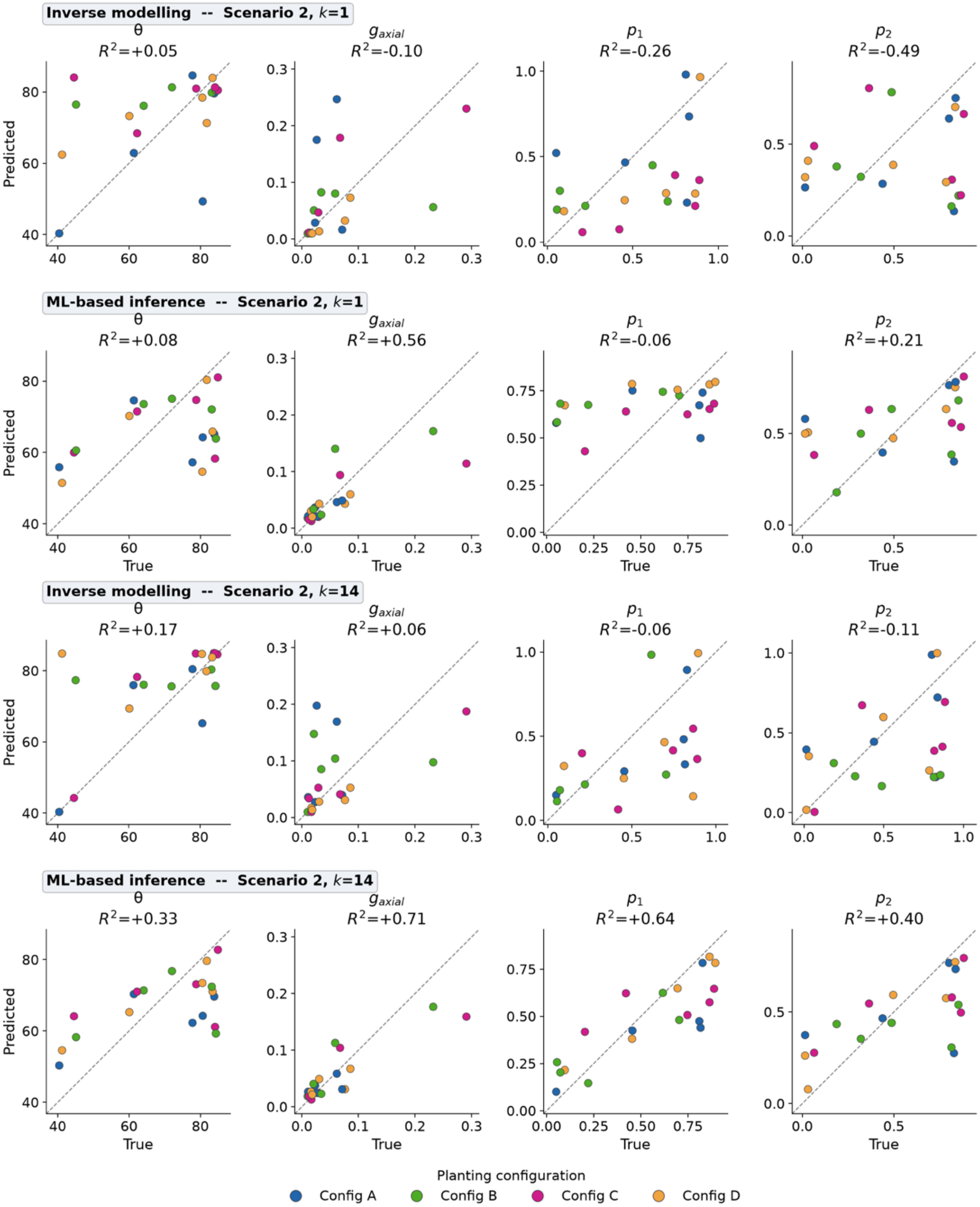


**Figure S5.** Parameter recovery for Scenario 2 (elongation parameters fixed at true values; four architectural parameters estimated) at $k = 1$ (rows 1-2) and $k = 14$ (rows 3-4). Layout and colour coding follow **Fig. 4**.
